# Genomic regions associated with diapause termination timing are enriched on the Z chromosome in *Cydia pomonella*

**DOI:** 10.64898/2026.12.21.775965

**Authors:** Christian Oehlmann, Peter Neulichedl, David G. Heckel, Jörg T. Wennmann, Roland Zelger, Katrin Janik, Johannes A. Jehle

## Abstract

Diapause is a seasonal developmental arrest that enables insects to survive predictable adverse environmental conditions. Diapause termination is characterized by the capability to resume from the suspended development. For the diapause termination of the codling moth *Cydia pomonella* (CM), a Z chromosomal inheritance was identified as one major factor, based on crossing experiments of laboratory selected CM colonies (Oehlmann et al., 2025). To validate this finding pooled whole-genome sequencing of CM laboratory colonies and CM field populations were combined with behavioural analyses of locomotive activity. By genome-wide differentiation analyses several candidate genomic regions associated with the diapause termination phenotype were identified. These regions include the genes *porcupine* and *brahma* which are proposed to have impact on diapause termination in other insects. Overall, a significant enrichment of candidate regions on the Z chromosome and several autosomes was found. On the other hand, experimental evidence of the involvement of the circadian clock in diapause termination by analysing the free running period of different diapause termination cohorts of CM were not found.

## Introduction

Diapause is a widespread seasonal adaptation in insects that enables survival during predictable adverse environmental conditions (Denlinger, 2022; Koštál, 2006). It is characterized by a hormonally regulated arrest of development, accompanied by extensive physiological and metabolic changes (Denlinger, 2002; Hahn & Denlinger, 2011; Lehmann et al., 2018; Pruisscher et al., 2022; von Schmalensee et al., 2024). While insect diapause induction has been extensively studied (Hutfilz, 2022; Koštál et al., 2016; Lehmann et al., 2016; Liu et al., 2023; Pruisscher et al., 2017; Pruisscher et al., 2021; Saunders, 2021; Yang et al., 2014), the mechanisms of diapause termination remain comparatively less understood (Kozak et al., 2019; Lehmann et al., 2017; Oehlmann et al., 2025; Suang et al., 2017).

Some hormonal pathways involved in diapause regulation have been described in several insect species (Bajgar et al., 2013; Denlinger, 2002; Hafeez et al., 2025; Mukai et al., 2022), but only few studies targeted the genomic architecture of diapause termination (Egan et al., 2015; Kozak et al., 2019; Oehlmann et al., 2025). In particular, there is no general conclusion whether such variation is driven by a small number of major loci, sex-linked regions, or a more polygenic architecture distributed across the genome. The variation in diapause termination found in nature is mainly selected on timing. Especially for plant feeding insects, the timing of diapause termination is a critical life-history trait, as it determines synchronisation with host plant phenology and environmental conditions (Koštál, 2006). Even small shifts in termination timing can have major ecological and evolutionary consequences, particularly in species with strong seasonal bottlenecks (Egan et al., 2015). The genetic basis of this timing variation is therefore of great interest for both the understanding of the evolutionary biology and for the management of insect plant pests.

The codling moth (CM), *Cydia pomonella*, represents a suitable model to investigate diapause termination. A long-term laboratory selection has produced two CM strains exhibiting consistently early (ES) and late (LS) diapause termination phenotypes differing by up to three months under natural temperature conditions. Previous crossing experiments had demonstrated a chromosomal contribution to variation in termination timing, suggesting a genetic basis that involves Z chromosomal, autosomal and possibly epigenetic factors (Oehlmann et al., 2025).

In the present study, we combined pooled whole-genome sequencing of CM laboratory strains and field populations with behavioural phenotyping of circadian rhythmicity to investigate the genetic architecture underlying diapause termination timing. By applying a differentiation analyses, we aimed to identify genomic regions consistently associated with early versus late termination phenotypes and to explore potential links between variation in diapause termination and circadian regulation.

## Material and Methods

### CM strains and populations used

The *C. pomonella* Early strain (ES) and Late strain (LS), as well as six different CM field populations collected in 2022 were used. All CM strains and populations are described in detail in Oehlmann et al., 2025. In brief, the ES and LS strains derived from a continued 15-year long laboratory selection of for early and late pupation starting in 2005. The CM field populations, which derived from southern German (JKI, SERC, LC) and from northern Italy (GOE, Bl55, ER) (Table 1), were collected via corrugated cardboards wrapped around tree stems in commercial or experimental apple orchards. At the end of the growing season, the cardboards were transferred for overwintering to the Laimburg Research Centre in South Tyrol, Italy. The diapausing larvae were individually placed in glass vials which allowed observing their further development. Overwintering was done in an open shelter outside, exposing the larvae to natural temperature and daylength.

**Table 1:** Field collected codling moth populations (Oehlmann et al., 2025). Given are the latitude and longitude and the country of the sampling sites, the start and end of pupation and the dates of selection of pupae used for pool-seq analysis. All codling moth individuals were collected in autumn 2022 and diapause termination was observed in 2023.

| **Field population** | **Latitude (°N)** | **Longitude (°E)** | **Country** | **Pupation Start** | **Pupation End** | **Pupation date of selected individuals** |
|---|---|---|---|---|---|---|
| LC | 47.72167 | 9.50472 | Germany | 13.03.2023 | 19.06.2023 | 15.05. - 19.06.23 |
| JKI | 49.44806 | 8.64222 | Germany | 23.03.2023 | 12.06.2023 | 18.05. - 12.06.23 |
| SERC | 49.37056 | 8.18639 | Germany | 20.03.2023 | 08.06.2023 | 08.05. - 08.06.23 |
| BL55 | 46.38414 | 11.28889 | Italy | 27.03.2023 | 12.06.2023 | 31.05. - 12.06.23 |
| ER | 44.45944 | 12.03056 | Italy | 03.04.2023 | 05.06.2023 | 12.05. - 31. 06.23 |
| GOE | 46.62028 | 10.76472 | Italy | 20.04.2023 | 12.06.2023 | 31.05. - 12.06.23 |

Diapause termination and pupation initiation after diapause was considered as equivalent for this species (Oehlmann et al., 2025). Checking for pupation was done two times per week starting from March 1^st^ . The strains ES and LS were overwintered at the same site as the field populations, but were reared under long day conditions (19:5 hours light:darkness (L:D), 20 °C, 60 % relative humidity (rH)) after pupation and were sent again into diapause in autumn under short day conditions (12:12 L:D, 20 °C, 60 % rH).

### Pooling and DNA extraction for Illumina sequencing

For pool-sequencing, the 25 last pupating males and females of each of the overwintered field populations (Table 1) and the LS were selected, whereas for ES, the 25 earliest pupating individuals were chosen. The pupae were kept frozen at -20 °C until further use.

The pupae of each sample were grinded together into fine powder in liquid nitrogen using a mortar and pestle. The homogenates (~25 mg each) were transferred to several chilled Eppendorf vials in order to prevent overloading of the column. DNA was extracted using the Ron’s Tissue DNA Mini Kit (Bioron GmbH, Römerberg, Germany). DNA quantity was confirmed using a NanoDrop 2000 (Thermo Fisher Scientific, USA) and the extracted DNA was pooled equimolar for each origin. Illumina sequencing (paired-end, 150 nt) was done on a NextSeq 2000 (StarSeq GmbH, Mainz, Germany) and up to 149 M reads were obtained per sample (Table 2). Additionally, one cohort of each ES larvae (sample ES_22) and LS larvae (sample LS_22) were subjected to long-read sequencing using Oxford Nanopore Technologies (ONT). For this, 20 diapausing larvae of each of the ES and LS strains were randomly selected and frozen at -80 °C to ensure death, then, they were transversally cut into half and the anterior halves were pooled under liquid nitrogen until homogenization. The homogenates were aliquoted (~80-100 mg each) into several Eppendorff vials and frozen at – 20 °C until further use or were directly subjected to DNA extraction. DNA was purified using the Monarch HMW DNA Extraction Kit for Tissue #T2060L (New England Biolabs). Concentration of DNA was measured using a Qubit fluorometer (Promega, Winsconsin, WI, USA) and the extracts of each strain were pooled. Library preparation was done using Ligation Sequencing Kit (SQK-ULK114, ONT, Oxford, UK) according to manufacturer’s protocol. All purification steps during library preparation were conducted using Agencourt AMPure XP beads (Beckman Coulter, Indianapolis, IN) according to manufacturer’s protocol. Sequencing libraries were loaded on FLO-MIN114 (R10.4.1) flow cells on a MinION Mk1b device (ONT, Oxford, UK). The device was connected to a NVIDIA Jetson Xavier AGX Developer Kit (NVIDIA, Santa Clara CA, USA) running on Ubuntu (version 18.04.6) as operating system and serving as a control unit for the MinION Mk1b (Lim et al., 2024). Basecalling was performed in Guppy v4.5.3. Quality assessment was conducted using nanoplot (version 1.42.0) and nanostat (1.4.0).

**Table 2:** Summary of sequencing metrics for samples used in CMH analysis. All samples were Illumina sequenced except ES_22 and LS_22, which were sequenced using ONT. Given are the origin, the year of pupation (pupated), the GC content (%), the mean sequencing depth (x), and the number of total aligned reads (millions), for each sample.

| **Sample** | **Origin** | **Pupated<br>in** | **% GC** | **Mean sequencing depth (x)** | **Total reads (M)** |
|---|---|---|---|---|---|
| **ES_19** | **Laboratory** | 2019 | 37.22 | 17.57 | 85.72 |
| **LS_19** | **Laboratory** | 2019 | 37.00 | 20.39 | 98.85 |
| **ES_22 (ONT)** | **Laboratory** | 2022 | 37.23 | 17.64 | 2.46 |
| **LS_22 (ONT)** | **Laboratory** | 2022 | 37.26 | 16.50 | 2.50 |
| **ES_24** | **Laboratory** | 2024 | 37.17 | 27.72 | 130.11 |
| **LS_24** | **Laboratory** | 2024 | 37.33 | 31.04 | 145.07 |
| **LC** | **Germany** | 2023 | 36.97 | 15.66 | 77.00 |
| **JKI** | **Germany** | 2023 | 37.09 | 27.95 | 133.79 |
| **SERC** | **Germany** | 2023 | 38.71 | 28.61 | 149.16 |
| **BI55** | **Italy** | 2023 | 37.15 | 25.69 | 121.45 |
| **ER** | **Italy** | 2023 | 37.20 | 28.20 | 135.18 |
| **GOE** | **Italy** | 2023 | 36.95 | 29.58 | 143.79 |

**Table 2:** Mean and standard deviation of free running period (frp) (hours) for male and female Cydia pomonella across different collections of field-sampled individuals (field_pop_2 = individuals of ER, LC, Bl55 and SERC, field_pop_3 = individuals of ER, LC, Bl55, GOE, JKI, field_pop_4 = individuals of ER, LC, BL55, GOE, JKI), as well as ES and LS. Pupation data includes the number of individuals (n) for each sex in each run. Pupation dates are provided from March to June, 2023. Differences between males and females as mean frp are presented, showing minor variations across the runs. SD = standard deviation.

| Run | Pupation Date | Sex | Mean frp [h] | SD frp [h] | n |
|---|---|---|---|---|---|
| *ES* | 20.03.2023 | female | 22.951 | 2.372 | 16 |
|  |  | male | 23.670 | 0.860 | 16 |
| *field_pop_2* | 08.05.2023 | female | 23.300 | 1.490 | 18 |
|  |  | male | 23.145 | 1.318 | 14 |
| *field_pop_3* | 15.05.2023 | female | 22.888 | 0.743 | 14 |
|  |  | male | 23.057 | 0.716 | 16 |
| *field_pop_4* | 31.05.2023 | female | 22.873 | 0.560 | 15 |
|  |  | male | 22.979 | 0.661 | 17 |
| *LS* | 15.06.2023 - 22.06.2023 | female | 23.344 | 0.334 | 11 |
|  |  | male | 23.131 | 1.231 | 20 |

### Trimming, alignment of Illumina and ONT reads

All paired-end Illumina reads were trimmed using Trim Galore (version 0.6.4) for Illumina adapters and a quality threshold of Q > 30. FastQC reports were generated for each sample during trimming to assess adapter removal and base quality profiles. The reads (including the ONT reads) were then aligned using BWA-MEM (part of Samtools (Li, 2013)) to the current (05 Nov 2025) Refseq genome on NCBI, GCA_033807575.1, hereafter referred to as “Wapato2018A”. Unless otherwise stated, the tools were run with the default parameters. The SAM output was converted to BAM format, sorted by read name, and processed using Samtools fixmate to ensure proper pairing information. By using Samtools (version 1.10), the BAM files were sorted by coordinates, duplicates were marked and removed, and reads were filtered by mapping quality > 20. All BAM files were finally indexed.

### Cochran-Mantel-Haenszel test using the Popoolation2 package

By applying Samtools (version 1.10) mpileup programme under default parameters the mpileup file was created. The mpileup file was then converted to the PoPoolation2 (version 1.201) sync format using the mpileup2sync.jar tool of the Popoolation2 package (Kofler et al., 2011) with Sanger quality encoding and a minimum base quality of 20. Differences in allele frequencies were tested using the Cochran–Mantel–Haenszel (CMH) test as implemented in PoPoolation2. The CMH test is used for identifying consistent changes between biological replicates (https://sourceforge.net/p/popoolation2/wiki/Tutorial/). The three independently sequenced yearly pools of the selected lines and the different extreme phenotypes of the field populations were considered to be biological replicates. The output of the test is a p-value that determines the probability of the genetic position being consistently differentiated between phenotypes in biological replicates. For readability the -log10(p-value) is displayed. A minimum allele counts of 5 was required, and only sites with per-sample read depths between 10 x and 200 x were retained to reduce noise from low coverage and coverage outliers.

In total, five comparisons were performed: (i) the three ES samples *versus* the three LS samples, (ii) the ES samples *versus* the three German field populations JKI, SERC and LC, (iii) the three ES samples *versus* the three Italian samples GOE, Bl55 and ER, (iv) the three LS samples *versus* the three German samples and (v) the three LS samples *versus* the three Italian samples.

CMH p-values were summarized in non-overlapping 10 kb windows. Given the large number of windows genome-wide, a filtering strategy to identify regions showing strong differentiation between ES and LS was applied. Windows were first required to be highly significant in the ES *versus* LS comparison (–log10(p) ≥ 15). Among those, only windows that were also significant in comparisons between ES and the German and Italian populations (–log10(p) ≥ 5), but not significant (–log10(p) ≤ 3) in the corresponding comparisons of LS versus German populations or LS versus Italian populations were retained. This approach highlights windows that are consistently differentiated in ES relative to the late pupation phenotypes and therefore be specific for an early diapause termination phenotype.

### Determining the free running period (frp)

Moths of the ES and LS and of different CM field populations were used to assess their free running period (frp) in a locomotive activity test. After diapause, pupae were collected, separated by sex, and incubated in a rearing chamber under controlled conditions (20 °C, 19:5 LD, 65% rH) until pupation. The adults were separated into five batches according to their hatching dates: (i) March 20, (ii) May 8, (iii), May 15, (iv) May 31, (v) June 6 to 22. The free running period was determined using a Locomotive Activity Monitor (Trikinetics Inc., MA, USA) under constant darkness (DD) at 20 °C and 65% rH for a period of 14 days. Male and female moths were tested simultaneously, so a potential effect of females attracting males cannot be fully excluded. Actograms were generated using the ActogramJ plugin for ImageJ (Schmid et al., 2011) and frps were calculated using the Lomb-Scargle periodogram, which is one of the most used metrics to determine free-running periods (Brown et al., 2019). To ensure accuracy, data from the first and last days of measurement were excluded from the analysis due to adaptation to DD at the beginning and potential energy depletion towards the end of the insect’s lifespan. Homogeneity of variance between runs and sexes was tested using Levene’s test followed by a one-way ANOVA comparing between runs and sexes. All statistical analyses, including linear regression, were performed using R (v3.3.3) on R Studio (2022.07.1+554), and plots were generated with the ggplot2 package (version 3.3.4) (Wickham, 2011).

## Results

### Sequencing metrics

Illumina sequencing of the samples produced between 77 M and 149 M reads per sample (Table 2). Nanopore produced around 2.5 M reads for each of the two samples. The mean genome-wide sequencing depth ranged from 15.66 x to 31.04 x across all samples. GC content was highly consistent, ranging from 36.95% to 38.71%, indicating no major compositional bias between laboratory strains and field populations.

### Consistent allele frequency differences assessed by CMH test

The CMH test, summarized in 10 kb windows, revealed strong divergence between the early and late phenotype by filtering for windows showing strong divergence between ES and LS (– log10(p) ≥ 15), a significant divergence between ES and both the German and Italian populations (–log10(p) ≥ 5), and no significant differentiation between LS and the pooled populations from Germany and Italy (–log10(p) ≤ 3). Hence, the identified windows were specific for the early phenotype (Figure 1).

**Figure 1:**
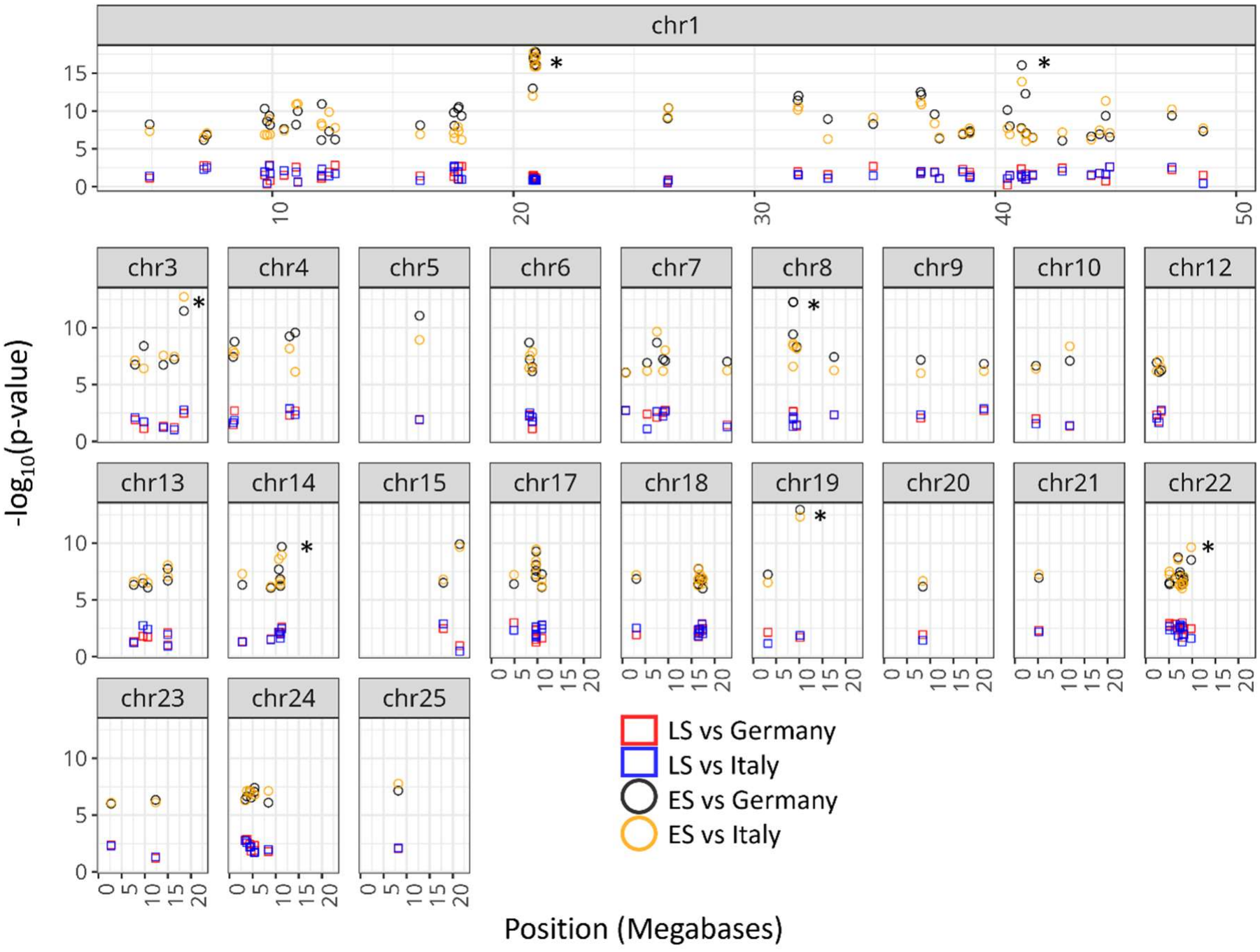
Genome-wide differentiation between early and late phenotypes, obtained from three ES samples (ES_19, ES_22, ES_24), three LS samples (LS_19, LS_22, LS_24) the three samples from Germany (LC, JKI, SERC) and the three samples from Italy (GOE, BI55, EM). CMH tests summarized in 10 kb windows. The y-axis represents –log10(p) values. Asterisks mark the seven windows with the highest differentiation signals that were examined in detail. Chr 2, chr 11, chr 16, chr 26 and chr 27 are not shown as they did not produce significantly different regions. Position of highly differentiated peaks, -log10(p-values) of each comparison and original chromosome length can be found in Supplementary Table S1.

Of the total 140 identified windows, 54 windows (38%) were located on the Z chromosome. Other windows were distributed on other chromosomes, while chr 2, chr 11, chr 16, chr 26 and chr 27 did not harbour any highly differentiated windows. The full list of the analysis is given in Supplementary Table S1. This highly Z-linked enrichment suggests a major role of the Z chromosome in the genetic control of diapause termination timing in CM.

To further characterize the strongest signals of differentiation, the seven windows with the highest –log10(p) values in the ES vs LS comparison were examined in detail and marked in Figure 2 with an asterisk. The two strongest differentiation peaks were located on the Z chromosome. The highest peak spanned the region between 20.8 Mb and 20.95 Mb and contained a single annotated gene, the *coiled-coil domain containing protein AGAP005037* (LOC133517668). The second peak was located between 41.1 Mb and 41.25 Mb and comprised a cluster of annotated genes. These included *protein-serine O-palmitoleoyltransferase porcupine* (LOC133523834), *ATP-dependent helicase brm* (LOC133523816), *zinc carboxypeptidase-like* (LOC133523823), *zinc finger protein 37-like* (LOC133523843), *large ribosomal subunit protein uL18* (LOC133523693), and *1-acyl-sn-glycerol-3-phosphate acyltransferase alpha-like* (LOC133523701). In addition to the two major peaks on the Z chromosome, four further highly significant peaks were located on the autosomes chr 3, chr 8, chr 14, chr 19 and chr 22.

**Figure 2:**
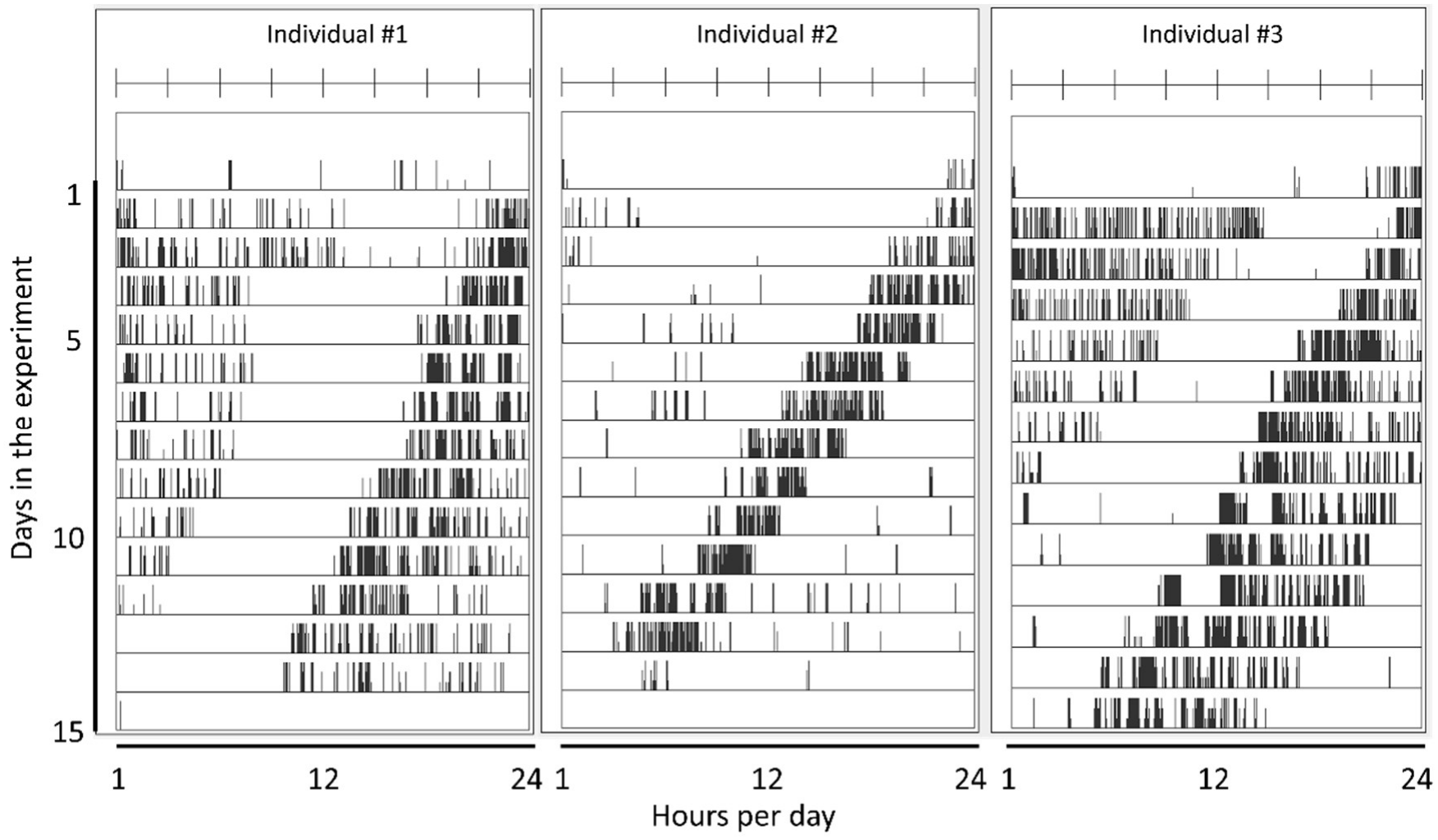
Single plotted actograms of three individual codling moth adults of the field_pop3. Individuals show a rhythmic behaviour for the full duration of 15 days in the experiment.

Each of these autosomal peaks contained one or a small number of annotated genes. The peak on chr 3 overlapped with sequences showing multiple BLAST hits across different lepidopteran genomes, without a clearly defined single-copy gene annotation. A gene annotated as *tyrosine kinase receptor Cad96Ca-like* (LOC133520489) was found in the peak on chr 8. Chr 14 harboured the *small ribosomal subunit protein uS9m* and two annotated genes, the *DNA polymerase epsilon catalytic subunit 1-like* (LOC133528395) and the *DNA polymerase epsilon catalytic subunit 1* (LOC133528390) were comprised on chr 19. The last peak on chr 22 overlapped with an uncharacterized protein (LOC13353006).

### Free running period in relation to diapause termination

To determine whether the timing of diapause termination is affected by the circadian rhythm, we compared the free running period (frp) of field collected individuals with the laboratory selected ES and LS strains.

Exemplary activity patterns are given in Figure 2, where the single plotted actograms of three individuals showed a shift of the onset of activity. In total, five pupation dates from March to June from different populations were measured. The mean frp and standard deviation are given in Table 2, while values for each individual are plotted in Figure 3. There was minimal variation in the frp across pupation timing and between sexes, except for ES, where males had a significantly longer frp than females, after a single very extreme outlier (frp >30) was excluded from the analysis (Wilcoxon-rank-sum-test, W = 39.5, p = 0.0137, p-value Bonferroni corrected for five tests). LS did not show a significant difference in sex (Wilcoxon-rank-sum-test, W = 149, p = 0.5595, p-value Bonferroni corrected for five tests). Homogeneity of variances between runs and sexes was tested using Levene’s test (p = 0.3181), and a one-way ANOVA on the entire dataset showed no significant difference overall between termination time points and sexes (p = 0.78), despite the significant pairwise difference between males and females of ES. A linear regression for each sex showed slight non-significant different trends for males and females, while males tend have a decreased frp with diapause termination timing and females tend to increase the frp in respect to diapause termination timing (Figure 3).

**Figure 3:**
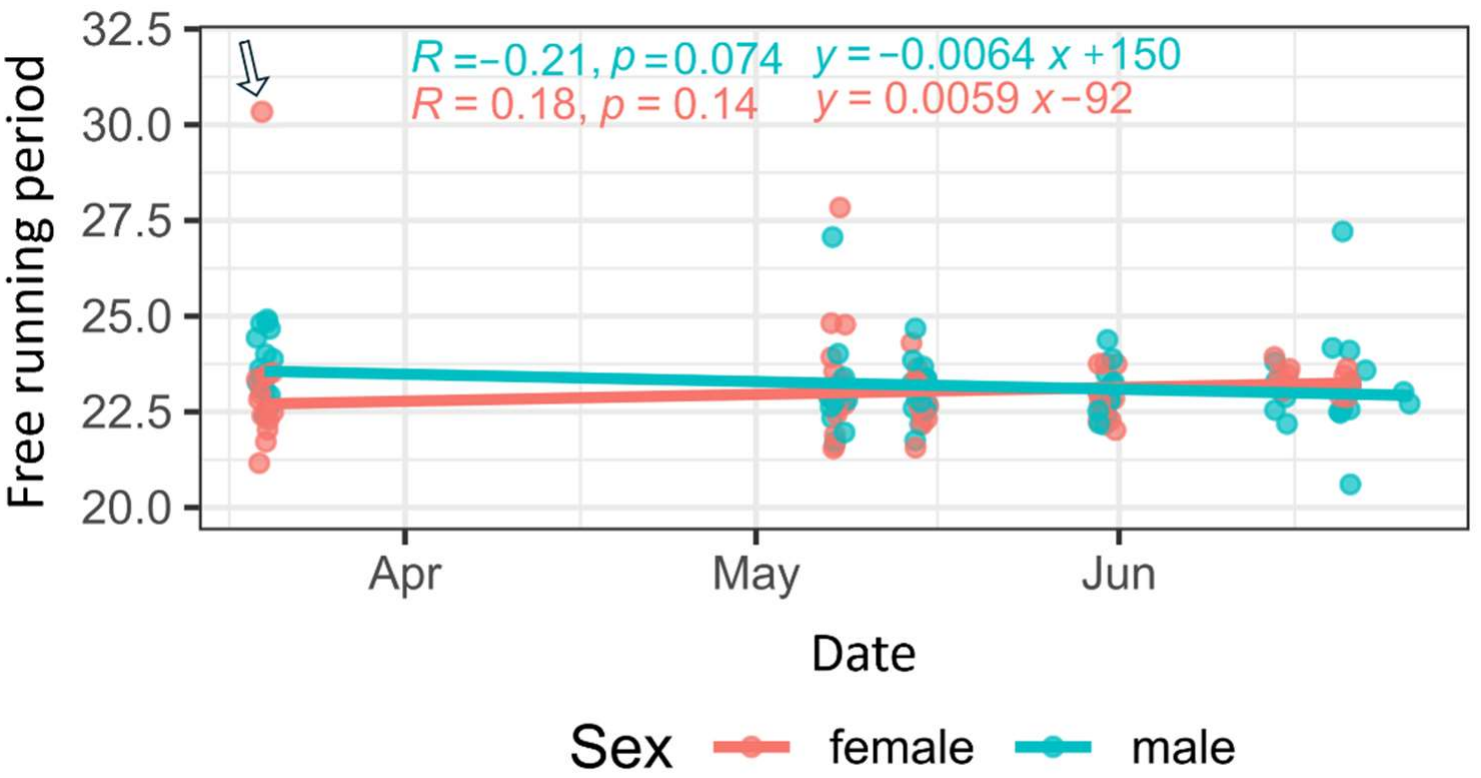
Linear regression of free running period (frp) of individual females (red) and males (turquoise) of different diapause termination dates (compare Table 3). Regressions were calculated using the geom-smooth() function using with method = “lm” in the ggplot2 package version 3.4.4. Outlier was marked with an arrow and excluded for regression.

## Discussion

The CMH analysis of pool-seq of ES, LS and different field populations from Germany and Italy revealed that a substantial proportion of highly differentiate candidate regions are located on the Z chromosome. This enrichment was consistent across the comparisons of ES against LS and both German and Italian field samples, while being consistently depleted for the comparisons of LS against the two field samples. Together, this pattern suggest that Z chromosomal loci contribute largely to the genetic architecture of diapause termination timing. Sex-linked loci are promising targets for evolution (Meisel & Connallon, 2013) due to the possibility to express the full phenotype in heterogametic individuals, irrespective whether the allele is recessive or dominant. For many insects like *Ostrinia furnacalis, Pieris napi* and *Leptinotarsa decemlineata*, diapause regulation has been associated with sex chromosomes (Fu et al., 2015; Lehmann et al., 2016; Pruisscher et al., 2017; Pruisscher et al., 2021) The CMH analysis corroborates previous work on *C. pomonella* which identified the Z chromosome proposed as one of the main carrier for diapause termination traits using crossing experiments between ES and LS (Oehlmann et al., 2025, Oehlmann et al., 2026).

Within the Z chromosome the highest peak was located between 20.8 Mb and 20.95 Mb and contained a single annotated gene, encoding a coiled-coil domain containing (CCDC) protein (AGAP005037/LOC133517668). This protein is abundant in many Lepidoptera like *Helicoverpa armigera* (Song et al., 2018) and *Agrotis segetum* (Wang et al., 2024). In the latter study, the authors report that the same CCDC protein is significantly associated with latitude change, which can be suspected to be associated with a change in diapause termination as well. The CCDC protein itself contains a coiled-coil domain, in which two alpha-helices wrap around each other. It’s exact function in insects is not clear. Furthermore, CCDC proteins are frequently involved in protein–protein interactions in eucaryotes and could affect regulatory complexes or cellular structure (Rose et al., 2005). It has been shown that proteins containing coiled-coil domains affect diapause termination of the aquatic crustacean *Artemia sinica* (Zhang et al., 2018).

The second peak located between 41.1 Mb and 41.25 Mb of the Z chromosome contains a cluster of genes including *porcupine, brahma (brm)*, a zinc finger protein gene and additional loci with diverse functions, suggesting that multiple tightly linked variants may contribute to the signal in this region.

Porcupine protein is involved in the Wingless/Integrated (Wnt) signalling (Godoy et al., 2021), coordinating the palmitoleoylation of the hairpin 2 of the Wnt protein, that enables the Wnt protein to act as a signal molecule (Liu et al., 2022). The Wnt signaling has been shown to control, together with the beta-catenin and Esrrb signaling, murine embryonic diapause (Fan et al., 2020) in mice epiblast cells during early embryogenesis. The *Wnt* activity seem to control the morphogenesis and long-term maintenance of the epiblast while the development is resting during diapause. Furthermore, *Wnt* has been shown to be a very early initiator of corona-induced diapause termination in the silkworm (Sun et al., 2026). In this study the authors used corona discharges (electrical discharges) to induce diapause termination and found via transcriptional analyses, that the Wnt signaling pathways are activated as early as 1 hour post treatment. The authors suggest, that *Wnt* (and another pathway) acts as initial responders in converting a physical stimulus into a development signal.

The gene *brm* that was also identified within the differentiation peak is associated with reproductive diapause in the cabbage beetle *Colaphellus bowring* (Tian et al., 2025). This gene encodes for a protein that is part of the brahma-associated protein (BAP) complex and the Polybromo-associated BAP (PBAP) complex. Both complexes are known to be highly conserved chromatin remodelling complexes in eukaryotes, that play a crucial role in regulating gene expression (Cenik & Shilatifard, 2021). In the study of Tian et al. (2025) RNAi was used to knockdown the expression of *brm* revealing both ovarian arrest and lipid accumulation in the beetles, which both are key signals for reproductive diapause. In the same study it was further shown that the PBAP complex controls diapause through the regulation of Juvenile-Hormone (JH) production by histone modification under short day conditions. The relative transcript abundance of key player genes in the JH pathway and the JH titre dropped significantly, with a substantial effect size in *brm* knockdowns, showing the importance of *brm* (within the PBAP complex) for diapause regulation. Changes in this gene could also alter the diapause regulation in the codling moth. Such epigenetic modification has been associated with diapause termination as proposed in the codling moth (Oehlmann et al., 2025) and in the diapause of the Asian corn borer (Lv et al., 2024).

The Zinc finger protein coding gene, together with the large ribosomal subunit protein coding gene, might hint at a regulatory pathway involved in diapause termination. Regulation of Zinc finger protein coding genes were shown before to affect diapause in *Trichogramma dendrolimi* (Zhang et al., 2020) and the cotton bollworm *H. armigera* (Bao & Xu, 2011). Unfortunately, the current literature does not give any clues about the functional role of the two specific Zinc finger proteins found here. Therefore, it is the first association of these two-zinc finger protein coding genes with diapause termination. One critical limitation in the interpretation of the Z chromosome must be mentioned. As males are ZZ and females are ZW, allele frequencies on the Z chromosome are influenced by the sex ratio of each pool. Therefore, Z-linked allele frequency estimates from mixed-sex pools should be interpreted with caution.

Beyond the Z linked loci, also the autosomal peaks contained genes with diverse molecular functions and no immediately obvious shared pathway. The peak on chr 8 contained a gene annotated as a *tyrosine kinase receptor (Cad96Ca-like)*. Receptor tyrosine kinases are central components of intracellular signalling pathways and regulate developmental and physiological processes. A potential role in diapause is its function as a high affinity JH receptor in insects (Li et al., 2025). As described above JH is a key player in diapause and therefore alterations of the JH pathway might be promising for alteration in diapause termination.

The peak on chromosome 19 contained two annotated DNA polymerase epsilon catalytic subunits, which are involved in DNA replication and cell cycle progression (Meng et al., 2020).

Likewise, the peak on chr 14 contained a ribosomal protein (uS9m) gene, indicating potential involvement of basic cellular processes such as transcription and translation. While this gene is not classically associated with diapause regulation, modulation of the core cellular activity may facilitate the transition from developmental arrest to resumed growth.

The chr 3 peak overlapped with sequences showing multiple blast hits across lepidopteran genomes, without a clearly defined single-copy annotation, which may indicate repetitive regions or transposable elements or poorly characterized regions. The chr 22 peak overlapped with an uncharacterized protein, indicating the possibility that currently unannotated genes may contribute to diapause timing variation.

The peaks found on chr 4 (Supplementary Table S.1) did not overlap with any annotated gene or a blast search was not pointing out a single gene. In Oehlmann et al. 2026, QTL analyses correlated the chr 4 - together with the Z chromosome - with diapause termination in CM. Furthermore, it located a novel paralog of *timeless* on this chromosome. This finding was based on testing the ES and LS and its progenies from back crossings but did not involve any CM field population. Since it is known that the phenotype and genotype of diapause can be changed very easily by laboratory conditions (Goto, 2009; Goto et al., 2006; Henrich & Denlinger, 1983; Tanaka & Murata, 2017), there might an unvoluntary selection have happened that changed the genetics of diapause termination here.

Overall, the autosomal peaks suggest a heterogeneous genetic architecture outside the Z chromosome, potentially involving both signalling components and general cellular machinery. Though one has to consider, that very strict thresholds for target windows were set up. One may find more genes associated with diapause termination by lowering threshold in the analysis. Furthermore, it might be beneficial to sequence also early individuals of the field populations to have an even better comparison of the early versus the late phenotype.

In addition to genomic differentiation, the hypothesis that diapause termination of CM correlates with a shift in the free-running period, as previously reported for *Ostrinia nubilalis* (Kozak et al., 2019) was tested. The rationale behind this hypothesis is that clock genes are known to regulate diapause in many insects (Gotthard & Wheat, 2019; Liu et al., 2023; Meuti & Denlinger, 2013; Pruisscher et al., 2021; Saunders, 2021). One of the functions of these genes is the orchestration of circadian rhythms, which can be measured by assaying locomotive activity (Kotwica-Rolinska et al., 2022). To investigate a potential link with diapause termination, different field populations and both ES and LS were examined immediately after diapause termination from early March through late June. The results showed a significant difference in the frp of males and females of the ES only. No other statistically significant differentiation, neither for the sex nor for the time point of pupation was found. A slight trend of the frp to decrease in males and increase in females in respect to diapause termination was observed.

In summary, pooled whole-genome sequencing was combined with behavioural phenotyping to investigate the genetic basis of diapause termination timing in *C. pomonella*. The analyses revealed a pronounced and consistent enrichment of highly differentiated regions on the Z chromosome, including both single annotated genes and gene clusters. Additional peaks on autosomes were associated with diverse functional categories. Although variation in free-running period was limited, sex-specific differences observed in the ES suggest a potential interaction between sex-linked genomic variation and circadian regulation. The strong Z-linked enrichment highlights the Z chromosome as key contributor to seasonal timing variation in *C. pomonella* and confirms previous findings based on crossing and back crossing experiments between ES and LS (Oehlmann et al., 2025, Oehlmann et al., 2026). Future functional analyses and fine-scale mapping approaches will be necessary to resolve the role of these potential candidates in diapause termination in CM.

## Data availability statement

The data of this study is publicly available at the European Nucleotide Archive under the BioProject PRJEB121153.

## Acknowledgments

The research was funded through institutional sources through the Laimburg Research Centre and the Julius Kühn-Institute, and the Max-Planck-Gesellschaft.

## Author contributions

Conceptualization: C.O., P.N., D.G.H., J.T.W., R.Z., J.A.J., K.J. Formal analysis: C.O. Funding acquisition: J.A.J., K.J. Investigation: C.O. Methodology: C.O. Project administration: J.A.J.,

K.J. Supervision: J.A.J., P.N., D.G.H., K.J., J.T.W. Visualization: C.O. Writing – original draft:

C.O. Writing – review & editing: C.O., P.N., D.G.H., J.T.W., R.Z., J.A.J., K.J.

## References

Bajgar, A., Jindra, M., & Dolezel, D. (2013). Autonomous regulation of the insect gut by circadian genes acting downstream of juvenile hormone signaling. Proceedings of the National Academy of Sciences of the USA, 110(11), 4416–4421. 10.1073/pnas.1217060110

Bao, B., & Xu, W.-H. (2011). Identification of gene expression changes associated with the initiation of diapause in the brain of the cotton bollworm, Helicoverpa armigera. BMC Genomics, 12(1), 224. 10.1186/1471-2164-12-224

Brown, L. A., Fisk, A. S., Pothecary, C. A., & Peirson, S. N. (2019). Telling the Time with a Broken Clock: Quantifying Circadian Disruption in Animal Models. Biology (Basel), 8(1). 10.3390/biology8010018

Cenik, B. K., & Shilatifard, A. (2021). COMPASS and SWI/SNF complexes in development and disease. Nature Reviews Genetics, 22(1), 38–58.

Denlinger, D. L. (2002). Regulation of Diapause. Annual Review of Entomology, 47, 93–122. 10.1146/annurev.ento.47.091201.145137

Denlinger, D. L. (2022). Insect Diapause. Cambridge University Press. 10.1017/9781108609364

Egan, S. P., Ragland, G. J., Assour, L., Powell, T. H. Q., Hood, G. R., Emrich, S., Nosil, P., & Feder, J. L. (2015). Experimental evidence of genome-wide impact of ecological selection during early stages of speciation-with-gene-flow. Ecological Letters, 18(8), 817–825. 10.1111/ele.12460

Fan, R., Kim, Y. S., Wu, J., Chen, R., Zeuschner, D., Mildner, K., Adachi, K., Wu, G., Galatidou, S., Li, J., Schöler, H. R., Leidel, S. A., & Bedzhov, I. (2020). Wnt/Beta-catenin/Esrrb signalling controls the tissue-scale reorganization and maintenance of the pluripotent lineage during murine embryonic diapause. Nature Communications, 11(1), 5499. 10.1038/s41467-020-19353-0

Fu, S., Chen, C., Xiao, L., He, H., & Xue, F. (2015). Inheritance of diapause in crosses between the northernmost and the southernmost strains of the Asian corn borer Ostrinia furnacalis. PLOS One, 10(2), e0118186. 10.1371/journal.pone.0118186

Godoy, J. A., Espinoza-Caicedo, J., & Inestrosa, N. C. (2021). Morphological neurite changes induced by porcupine inhibition are rescued by Wnt ligands. Cell Communication and Signaling, 19(1), 87. 10.1186/s12964-021-00709-y

Goto, S. G. (2009). Genetic analysis of diapause capability and association between larval and pupal photoperiodic responses in the flesh fly Sarcophaga similis. Physiological Entomology, 34(1), 46–51.

Goto, S. G., Han, B., & Denlinger, D. L. (2006). A nondiapausing variant of the flesh fly, Sarcophaga bullata, that shows arrhythmic adult eclosion and elevated expression of two circadian clock genes, period and timeless. Journal of Insect Physiology, 52(11-12), 1213–1218. 10.1016/j.jinsphys.2006.09.003

Gotthard, K., & Wheat, C. W. (2019). Diapause: Circadian Clock Genes Are at It Again. Current Biology, 29(23), R1245–R1246. 10.1016/j.cub.2019.10.029

Hafeez, A., Wang, K., Liu, W., & Wang, X. P. (2025). Juvenile hormone regulates reproductive diapause through both canonical and noncanonical pathways in the bean bug Riptortus pedestris. Insect Biochemistry and Molecular Biology, 177, 104233. 10.1016/j.ibmb.2024.104233

Hahn, D. A., & Denlinger, D. L. (2011). Energetics of insect diapause. Annual Reviews in Entomology, 56, 103–121. 10.1146/annurev-ento-112408-085436

Henrich, V. C., & Denlinger, D. L. (1983). Genetic differences in pupal diapause incidence between two selected strains of the flesh fly. Journal of Heredity, 74(5), 371–374. 10.1093/oxfordjournals.jhered.a109813

Hutfilz, C. (2022). Endocrine Regulation of Lifespan in Insect Diapause. Frontiers in Physiology, 13, 825057. 10.3389/fphys.2022.825057

Kofler, R., Pandey, R. V., & Schlötterer, C. (2011). PoPoolation2: identifying differentiation between populations using sequencing of pooled DNA samples (Pool-Seq). Bioinformatics, 27(24), 3435–3436. 10.1093/bioinformatics/btr589

Koštál, V. (2006). Eco-physiological phases of insect diapause. Journal of Insect Physiology, 52(2), 113–127. 10.1016/j.jinsphys.2005.09.008

Koštál, V., Mollaei, M., & Schöttner, K. (2016). Diapause induction as an interplay between seasonal token stimuli, and modifying and directly limiting factors: hibernation in Chymomyza costata. Physiological Entomology, 41(4), 344–357. 10.1111/phen.12159

Kotwica-Rolinska, J., Chodakova, L., Smykal, V., Damulewicz, M., Provaznik, J., Wu, B. C., Hejnikova, M., Chvalova, D., & Dolezel, D. (2022). Loss of timeless underlies an evolutionary transition within the circadian clock. Molecular Biology and Evolution, 39(1). 10.1093/molbev/msab346

Kozak, G. M., Wadsworth, C. B., Kahne, S. C., Bogdanowicz, S. M., Harrison, R. G., Coates, B. S., & Dopman, E. B. (2019). Genomic basis of circannual rhythm in the european corn borer moth. Current Biology, 29(20), 3501–3509 e3505. 10.1016/j.cub.2019.08.053

Lehmann, P., Margus, A., & Lindström, L. (2016). Inheritance patterns of photoperiodic diapause induction in Leptinotarsa decemlineata. Physiological Entomology, 41(3), 218–223. 10.1111/phen.12145

Lehmann, P., Pruisscher, P., Koštál, V., Moos, M., Šimek, P., Nylin, S., Agren, R., Väremo, L., Wiklund, C., Wheat, C. W., & Gotthard, K. (2018). Metabolome dynamics of diapause in the butterfly Pieris napi: distinguishing maintenance, termination and post-diapause phases. Journal of Experimental Biology, 221(2). 10.1242/jeb.169508

Lehmann, P., Van Der Bijl, W., Nylin, S., Wheat, C. W., & Gotthard, K. (2017). Timing of diapause termination in relation to variation in winter climate. Physiological Entomology, 42(3), 232–238. 10.1111/phen.12188

Li, H. (2013). Aligning sequence reads, clone sequences and assembly contigs with BWA-MEM. arXiv preprint 1303.3997.

Li, Y. X., Kang, X. L., Li, Y. L., Wang, X. P., Yan, Q., Wang, J. X., & Zhao, X. F. (2025). Receptor tyrosine kinases CAD96CA and FGFR1 function as the cell membrane receptors of insect juvenile hormone. Elife, 13. 10.7554/eLife.97189

Liu, X., Cai, L., Zhu, L., Tian, Z., Shen, Z., Cheng, J., Zhang, S., Li, Z., & Liu, X. (2023). Mutation of the clock gene timeless disturbs diapause induction and adult emergence rhythm in Helicoverpa armigera. Pest Management Science. 10.1002/ps.7363

Liu, Y., Qi, X., Donnelly, L., Elghobashi-Meinhardt, N., Long, T., Zhou, R. W., Sun, Y., Wang, B., & Li, X. (2022). Mechanisms and inhibition of Porcupine-mediated Wnt acylation. Nature, 607(7920), 816–822. 10.1038/s41586-022-04952-2

Lv, P., Yang, X., Zhao, X., Zhao, Z., & Du, J. (2024). Genome-wide profiles of H3K9me3, H3K27me3 modifications, and DNA methylation during diapause of Asian corn borer (Ostrinia furnacalis). Genome Research, 34(5), 725–739. 10.1101/gr.278661.123

Meisel, R. P., & Connallon, T. (2013). The faster-X effect: integrating theory and data. Trends in Genetics, 29(9), 537–544. 10.1016/j.tig.2013.05.009

Meng, X., Wei, L., Devbhandari, S., Zhang, T., Xiang, J., Remus, D., & Zhao, X. (2020). DNA polymerase ε relies on a unique domain for efficient replisome assembly and strand synthesis. Nature Communications, 11(1), 2437. 10.1038/s41467-020-16095-x

Meuti, M. E., & Denlinger, D. L. (2013). Evolutionary links between circadian clocks and photoperiodic diapause in insects. Integrative and Comparative Biology, 53(1), 131–143. 10.1093/icb/ict023

Mukai, A., Mano, G., Des Marteaux, L., Shinada, T., & Goto, S. G. (2022). Juvenile hormone as a causal factor for maternal regulation of diapause in a wasp. Insect Biochemistry and Molecular Biology, 144, 103758. 10.1016/j.ibmb.2022.103758

Oehlmann, C., Neulichedl, P., Heckel, D. G., Wennmann, J. T., Zelger, R., Jehle, J. A., & Janik, K. (2025). Chromosomal influence on variation in the timing of diapause termination in Cydia pomonella. Journal of Insect Physiology, 104904.

Oehlmann, C., Heckel, D. G., Dörsam, L., Neulichedl, P., Wennmann, J. T., Zelger, R., Janik, K., Jehle, J.A. (2026). Genetic mapping of diapause termination in Cydia pomonella. bioRxiv 2026.12.15.770991; doi: 10.64898/2026.12.15.770991

Pruisscher, P., Larsdotter-Mellström, H., Stefanescu, C., Nylin, S., Wheat, C. W., & Gotthard, K. (2017). Sex-linked inheritance of diapause induction in the butterfly Pieris napi. Physiological Entomology, 42(3), 257–265. 10.1111/phen.12194

Pruisscher, P., Lehmann, P., Nylin, S., Gotthard, K., & Wheat, C. W. (2022). Extensive transcriptomic profiling of pupal diapause in a butterfly reveals a dynamic phenotype. Molecular Ecology, 31(4), 1269–1280. 10.1111/mec.16304

Pruisscher, P., Nylin, S., Wheat, C. W., & Gotthard, K. (2021). A region of the sex chromosome associated with population differences in diapause induction contains highly divergent alleles at clock genes. Evolution, 75(2), 490–500. 10.1111/evo.14151

Rose, A., Schraegle, S. J., Stahlberg, E. A., & Meier, I. (2005). Coiled-coil protein composition of 22 proteomes--differences and common themes in subcellular infrastructure and traffic control. BMC Evolutionary Biology, 5, 66. 10.1186/1471-2148-5-66

Saunders, D. (2021). A comparative study of circadian rhythmicity and photoperiodism in closely related species of blow flies: external coincidence, maternal induction, and diapause at northern latitudes. Journal of Biological Rhythms, 36(6), 532–547. 10.1177/07487304211054419

Schmid, B., Helfrich-Förster, C., & Yoshii, T. (2011). A New ImageJ Plug-in “ActogramJ” for Chronobiological Analyses. Journal of Biological Rhythms, 26(5), 464–467. 10.1177/0748730411414264

Song, S. V., Anderson, C., Good, R. T., Leslie, S., Wu, Y., Oakeshott, J. G., & Robin, C. (2018). Population differentiation between Australian and Chinese Helicoverpa armigera occurs in distinct blocks on the Z-chromosome. Bulletin of Entomological Research, 108(6), 817–830. 10.1017/S0007485318000081

Suang, S., Manaboon, M., Singtripop, T., Hiruma, K., Kaneko, Y., Tiansawat, P., Neumann, P., & Chantawannakul, P. (2017). Larval diapause termination in the bamboo borer, Omphisa fuscidentalis. PLOS One, 12(4), e0174919. 10.1371/journal.pone.0174919

Sun, Q., Liu, X., Zhang, G., Chen, X., Xie, W., Wang, P., Wang, X., Cui, Q., & Zhang, Y. (2026). Hippo and Wnt as Early Initiators: Integrated Multi-Omics Reveals the Signaling Basis for Corona-Induced Diapause Termination in Silkworm. Insects, 17(1). 10.3390/insects17010123

Tanaka, K., & Murata, K. (2017). Genetic Basis Underlying Rapid Evolution of an Introduced Insect Ophraella communa (Coleoptera: Chrysomelidae): Heritability of Photoperiodic Response. Environmental Entomology, 46(1), 167–173. 10.1093/ee/nvw142

Tian, Z., Wang, K., Guo, S., Li, J. X., King-Jones, K., Zhu, F., Liu, W., & Wang, X. P. (2025). The PBAP chromatin remodeling complex mediates summer diapause via H3K4me3-driven juvenile hormone regulation in Colaphellus bowringi. Proceedings of the National Academy of Sciences of the USA, 122(12), e2422328122. 10.1073/pnas.2422328122

von Schmalensee, L., Süess, P., Roberts, K. T., Gotthard, K., & Lehmann, P. (2024). A quantitative model of temperature-dependent diapause progression. Proceedings of the National Academy of Sciences of the USA, 121(36), e2407057121. 10.1073/pnas.2407057121

Wang, P., Jin, M., Wu, C., Peng, Y., He, Y., Wang, H., & Xiao, Y. (2024). Population genomics of Agrotis segetum provide insights into the local adaptive evolution of agricultural pests. BMC Biology, 22(1), 42. 10.1186/s12915-024-01844-x

Wickham, H. (2011). ggplot2. Wiley Interdisciplinary Reviews: Computational Statistics, 3(2), 180–185. https://CRAN.R-project.org/package=ggplot2

Yang, H.-Z., Tu, X.-Y., Xia, Q.-W., He, H.-M., Chen, C., & Xue, F.-S. (2014). Photoperiodism of diapause induction and diapause termination in Ostrinia furnacalis. Entomologia Experimentalis et Applicata, 153(1), 34–46. 10.1111/eea.12226

Zhang, W., Yao, F., Zhang, H., Li, N., Zou, X., Sui, L., & Hou, L. (2018). The Potential Roles of the Apoptosis-Related Protein PDRG1 in Diapause Embryo Restarting of Artemia sinica. International Journal of Molecular Sciences, 19(1). 10.3390/ijms19010126

Zhang, X., Du, W., Zhang, J., Zou, Z., & Ruan, C. (2020). High-throughput profiling of diapause regulated genes from Trichogramma dendrolimi (Hymenoptera: Trichogrammatidae). BMC Genomics, 21(1), 864. 10.1186/s12864-020-07285-4

