## Supplementary file for "Genomic regions associated with diapause termination timing are enriched on the Z chromosome in *Cydia pomonella*"

*to whom correspondence should be sent: Christian.oehlmann@julius-kuehn.de

Table S1: Results of the CMH test. Given are the window number, the start of the 10 kb window and the values for each of the 4 comparisons after filtering for ES vs LS > 15 and the chromosome the differentiated window is on.

| Window | window_start | EvsGer | EvsIta | LvsGer | LvsIta | chromosome |
| --- | --- | --- | --- | --- | --- | --- |
| 1 | 10480000 | 7.6 | 7.4 | 1.5 | 2.1 | chr1 |
| 2 | 10980000 | 8.2 | 10.9 | 2.6 | 1.9 | chr1 |
| 3 | 11050000 | 10 | 10.9 | 0.7 | 0.6 | chr1 |
| 4 | 12030000 | 6.2 | 8.4 | 1.1 | 1.5 | chr1 |
| 5 | 12050000 | 10.9 | 8.1 | 1.3 | 2.3 | chr1 |
| 6 | 12350000 | 7.3 | 9.9 | 1.9 | 1.4 | chr1 |
| 7 | 12600000 | 6.2 | 7.8 | 2.8 | 1.7 | chr1 |
| 8 | 16130000 | 8.1 | 6.9 | 1.4 | 0.8 | chr1 |
| 9 | 17530000 | 9.8 | 7.1 | 1.3 | 2.6 | chr1 |
| 10 | 17550000 | 8.1 | 6.4 | 2 | 2.7 | chr1 |
| 11 | 17700000 | 10.3 | 7.9 | 1.1 | 2 | chr1 |
| 12 | 17730000 | 10.5 | 7.4 | 2.7 | 1 | chr1 |
| 13 | 17850000 | 9.3 | 6.2 | 2.7 | 1 | chr1 |
| 14 | 20800000 | 13 | 12 | 1.4 | 0.8 | chr1 |
| 15 | 20830000 | 17 | 17.7 | 1.5 | 1 | chr1 |
| 16 | 20850000 | 16.7 | 16.6 | 1.2 | 1.1 | chr1 |
| 17 | 20880000 | 16.1 | 15.8 | 1.3 | 0.9 | chr1 |
| 18 | 20900000 | 17.8 | 17.2 | 0.8 | 0.9 | chr1 |
| 19 | 20930000 | 17.6 | 17.1 | 1.2 | 0.9 | chr1 |
| 20 | 20950000 | 16 | 15.8 | 0.9 | 0.8 | chr1 |
| 21 | 26400000 | 9 | 9.2 | 0.7 | 0.5 | chr1 |
| 22 | 26430000 | 10.4 | 10.4 | 0.9 | 0.9 | chr1 |
| 23 | 31800000 | 11.4 | 10.1 | 2 | 1.6 | chr1 |
| 24 | 31830000 | 12 | 10.6 | 1.5 | 1.6 | chr1 |
| 25 | 33050000 | 8.9 | 6.3 | 1.6 | 1.1 | chr1 |
| 26 | 34930000 | 8.3 | 9.1 | 2.7 | 1.5 | chr1 |
| 27 | 36900000 | 12.5 | 11.2 | 1.9 | 1.7 | chr1 |
| 28 | 36930000 | 12.1 | 10.8 | 2 | 2 | chr1 |
| 29 | 37480000 | 9.6 | 8.3 | 2 | 1.9 | chr1 |
| 30 | 37680000 | 6.4 | 6.5 | 1.1 | 1.1 | chr1 |
| 31 | 38650000 | 6.9 | 7.1 | 2.3 | 2 | chr1 |
| 32 | 38930000 | 7.1 | 7.7 | 1.9 | 1.2 | chr1 |
| 33 | 38950000 | 7.3 | 7 | 1.5 | 1.3 | chr1 |
| 34 | 40500000 | 10.1 | 7.7 | 0.2 | 1.1 | chr1 |
| 35 | 40600000 | 8 | 6.9 | 1.4 | 1.5 | chr1 |
| 36 | 41080000 | 7.7 | 7.6 | 2.4 | 1.6 | chr1 |
| 37 | 41100000 | 16 | 13.9 | 1.4 | 1.3 | chr1 |
| 38 | 41250000 | 12.3 | 6.9 | 1.7 | 1 | chr1 |
| 39 | 41280000 | 7.1 | 6 | 1 | 1.4 | chr1 |
| 40 | 41550000 | 6.5 | 6.4 | 1.6 | 1.5 | chr1 |
| 41 | 42780000 | 6.1 | 7.2 | 2.5 | 2 | chr1 |
| 42 | 43980000 | 6.6 | 6.2 | 1.4 | 1.6 | chr1 |
| 43 | 44330000 | 6.9 | 7.4 | 1.8 | 1.8 | chr1 |

| | | | | | | |
|---|---|---|---|---|---|---|
| 44 | 44580000 | 9.4 | 11.3 | 0.8 | 1.6 | chr1 |
| 45 | 44750000 | 6.6 | 7.1 | 2.6 | 2.6 | chr1 |
| 46 | 47330000 | 9.4 | 10.2 | 2.3 | 2.6 | chr1 |
| 47 | 48630000 | 7.3 | 7.7 | 1.5 | 0.4 | chr1 |
| 48 | 4900000 | 8.2 | 7.3 | 1.2 | 1.4 | chr1 |
| 49 | 7150000 | 6.2 | 6.5 | 2.8 | 2.3 | chr1 |
| 50 | 7275000 | 6.8 | 7.1 | 2.8 | 2.5 | chr1 |
| 51 | 9675000 | 10.3 | 6.9 | 1.6 | 2 | chr1 |
| 52 | 9775000 | 8.6 | 6.8 | 0.3 | 0.5 | chr1 |
| 53 | 9875000 | 9.4 | 8.9 | 2.9 | 2.7 | chr1 |
| 54 | 9900000 | 8.2 | 6.9 | 0.8 | 1.7 | chr1 |
| 55 | 14030000 | 6.7 | 7.6 | 1.3 | 1.2 | chr3 |
| 56 | 16380000 | 7.2 | 7.5 | 1.2 | 1 | chr3 |
| 57 | 18480000 | 11.5 | 12.7 | 2.5 | 2.8 | chr3 |
| 58 | 7900000 | 6.8 | 7.1 | 1.9 | 2.1 | chr3 |
| 59 | 9800000 | 8.4 | 6.4 | 1.1 | 1.7 | chr3 |
| 60 | 1.30E+07 | 9.3 | 8.2 | 2.3 | 2.9 | chr4 |
| 61 | 1100000 | 8.8 | 7.8 | 2.7 | 1.9 | chr4 |
| 62 | 14230000 | 9.6 | 6.1 | 2.7 | 2.4 | chr4 |
| 63 | 825000 | 7.4 | 8 | 1.5 | 1.6 | chr4 |
| 64 | 12800000 | 11.1 | 8.9 | 1.9 | 1.9 | chr5 |
| 65 | 8200000 | 8.7 | 6.5 | 2.3 | 2.2 | chr6 |
| 66 | 8325000 | 7.2 | 7.6 | 2.3 | 2.5 | chr6 |
| 67 | 8850000 | 6.2 | 6.5 | 1.7 | 2.1 | chr6 |
| 68 | 8875000 | 6.6 | 7.9 | 1.1 | 1.8 | chr6 |
| 69 | 22700000 | 7 | 6.2 | 1.4 | 1.3 | chr7 |
| 70 | 5375000 | 6.9 | 6.2 | 2.4 | 1.1 | chr7 |
| 71 | 750000 | 6.1 | 6 | 2.7 | 2.7 | chr7 |
| 72 | 7500000 | 8.7 | 9.7 | 2.1 | 2.6 | chr7 |
| 73 | 8825000 | 7.2 | 6.2 | 2.5 | 2.2 | chr7 |
| 74 | 9275000 | 7.1 | 8 | 2.8 | 2.7 | chr7 |
| 75 | 17500000 | 7.4 | 6.3 | 2.4 | 2.3 | chr8 |
| 76 | 8625000 | 9.4 | 6.6 | 2 | 2 | chr8 |
| 77 | 8650000 | 12.3 | 8.6 | 2.6 | 1.3 | chr8 |
| 78 | 8675000 | 12.3 | 8.4 | 2.6 | 2.1 | chr8 |
| 79 | 9400000 | 8.3 | 8.2 | 1.4 | 1.5 | chr8 |
| 80 | 21600000 | 6.8 | 6.2 | 2.7 | 2.9 | chr9 |
| 81 | 7925000 | 7.2 | 6 | 2.1 | 2.4 | chr9 |
| 82 | 11850000 | 7.1 | 8.4 | 1.4 | 1.4 | chr10 |
| 83 | 4525000 | 6.7 | 6.4 | 2 | 1.6 | chr10 |
| 84 | 2325000 | 6.9 | 6.2 | 2.3 | 2 | chr12 |
| 85 | 2825000 | 6.1 | 7.1 | 1.8 | 1.6 | chr12 |
| 86 | 3300000 | 6.3 | 6.5 | 2.7 | 2.8 | chr12 |
| 87 | 1.50E+07 | 6.7 | 7.1 | 1 | 0.9 | chr13 |
| 88 | 10650000 | 6.1 | 6.5 | 1.7 | 2.4 | chr13 |
| 89 | 14980000 | 7.7 | 8.1 | 2.1 | 1.9 | chr13 |
| 90 | 7625000 | 6.3 | 6.6 | 1.3 | 1.2 | chr13 |
| 91 | 9625000 | 6.5 | 6.9 | 1.8 | 2.7 | chr13 |

| | | | | | | |
|---|---|---|---|---|---|---|
| 92 | 10680000 | 7.7 | 8.6 | 2.2 | 2.2 | chr14 |
| 93 | 10980000 | 6.8 | 6.7 | 2 | 1.6 | chr14 |
| 94 | 11030000 | 6.2 | 6.4 | 2.1 | 2 | chr14 |
| 95 | 11330000 | 9.7 | 8.9 | 2.6 | 2.5 | chr14 |
| 96 | 2775000 | 6.3 | 7.3 | 1.3 | 1.3 | chr14 |
| 97 | 8950000 | 6.1 | 6.2 | 1.5 | 1.5 | chr14 |
| 98 | 17950000 | 6.5 | 6.8 | 2.5 | 2.9 | chr15 |
| 99 | 21480000 | 9.9 | 9.7 | 1 | 0.5 | chr15 |
| 100 | 10930000 | 6.1 | 6.7 | 1.6 | 2.4 | chr17 |
| 101 | 10950000 | 7.3 | 6.2 | 2.8 | 2.8 | chr17 |
| 102 | 4900000 | 6.4 | 7.2 | 3 | 2.3 | chr17 |
| 103 | 9625000 | 7 | 7.2 | 2.3 | 2 | chr17 |
| 104 | 9650000 | 7.6 | 8 | 2.4 | 2.6 | chr17 |
| 105 | 9675000 | 8.1 | 8.4 | 1.3 | 1.7 | chr17 |
| 106 | 9700000 | 9.3 | 9.5 | 1.5 | 1.8 | chr17 |
| 107 | 16430000 | 6.4 | 6.8 | 2.3 | 1.8 | chr18 |
| 108 | 16480000 | 6.4 | 6.3 | 2.2 | 2.4 | chr18 |
| 109 | 16500000 | 7.7 | 7.8 | 1.7 | 2.1 | chr18 |
| 110 | 16800000 | 6.9 | 7.2 | 2.2 | 2.4 | chr18 |
| 111 | 17280000 | 6.8 | 6.9 | 2.9 | 2.8 | chr18 |
| 112 | 17380000 | 6.8 | 6.4 | 2.5 | 2.3 | chr18 |
| 113 | 17400000 | 6 | 6.9 | 2.5 | 2 | chr18 |
| 114 | 3050000 | 6.9 | 7.2 | 1.9 | 2.5 | chr18 |
| 115 | 10150000 | 12.9 | 12.3 | 1.7 | 1.9 | chr19 |
| 116 | 3175000 | 7.2 | 6.5 | 2.1 | 1.2 | chr19 |
| 117 | 8375000 | 6.2 | 6.7 | 1.9 | 1.4 | chr20 |
| 118 | 5150000 | 6.9 | 7.3 | 2.3 | 2.2 | chr21 |
| 119 | 5075000 | 6.5 | 7.5 | 2.9 | 2.6 | chr22 |
| 120 | 5100000 | 6.4 | 7.2 | 2.8 | 2.3 | chr22 |
| 121 | 6325000 | 6.9 | 6.5 | 2.9 | 2.3 | chr22 |
| 122 | 6950000 | 8.7 | 8.6 | 2.5 | 1.8 | chr22 |
| 123 | 7325000 | 7.2 | 6.3 | 2.5 | 2.5 | chr22 |
| 124 | 7350000 | 7.4 | 7 | 2.6 | 2.7 | chr22 |
| 125 | 7375000 | 7.1 | 6.2 | 2.7 | 2.8 | chr22 |
| 126 | 7825000 | 6.7 | 6 | 1.7 | 1.3 | chr22 |
| 127 | 7850000 | 6.4 | 6.5 | 3 | 2.7 | chr22 |
| 128 | 8150000 | 6.8 | 6.5 | 2.5 | 2 | chr22 |
| 129 | 8175000 | 7 | 7 | 2.5 | 1.9 | chr22 |
| 130 | 9775000 | 8.5 | 9.6 | 2.5 | 1.6 | chr22 |
| 131 | 12350000 | 6.3 | 6.1 | 1.2 | 1.3 | chr23 |
| 132 | 2725000 | 6 | 6.1 | 2.4 | 2.3 | chr23 |
| 133 | 3425000 | 6.4 | 6.3 | 2.8 | 2.7 | chr24 |
| 134 | 3775000 | 6.6 | 7.1 | 2.9 | 2.6 | chr24 |
| 135 | 4375000 | 7.1 | 7.1 | 2.4 | 2.2 | chr24 |
| 136 | 4675000 | 6.5 | 7 | 1.8 | 2.2 | chr24 |
| 137 | 5400000 | 7 | 6.8 | 2.3 | 1.7 | chr24 |
| 138 | 5425000 | 7.4 | 6.8 | 1.9 | 1.8 | chr24 |
| 139 | 8425000 | 6.1 | 7.1 | 1.8 | 2 | chr24 |

| | | | | | | |
| --- | --- | --- | --- | --- | --- | --- |
| 140 | 8200000 | 7.2 | 7.8 | 2 | 2.1 | chr25 |
